# Reliance on an Individual’s Longitudinal Data Relative to Population Data in General Precision Health Settings

**DOI:** 10.64898/2026.12.03.771194

**Authors:** Nicholas J. Schork, Laura H. Goetz

**Author notes:** Address Correspondence To: Nicholas J. Schork, Ph.D., The Translational Genomics Research Institute (TGen), a part of the City of Hope National Medical Center, 445 N. Fifth Street, Phoenix, AZ 85004.

## Abstract

Precision medicine focuses on tailoring preventive and disease treatment interventions to an individual’s basic genomic, pathophysiologic, environmental exposure, and behavioral profile. Tailoring new, or matching existing, interventions to an individual’s profile requires an in-depth understanding of the state of the processes and measures underlying that individual’s health profile as well as their trajectories. Although data on other individuals can be of use in making claims about any particular target individual’s health status or trajectory (e.g., via synthetic control and digital twin strategies), the reliance on population data diminishes as more longitudinal data are collected on the target individual. We provide insight into this reliance in three basic scenarios of relevance to precision medicine: 1. estimating a target individual’s baseline level of a health metric or clinically meaningful measure (e.g., blood pressure, intrinsic capacity, epigenetic clock, pharmacokinetic biomarker, etc.); 2. determining the temporal trend of a health metric and predicting future values of that metric for that individual; and 3. evaluating the probability and perhaps outlying nature of future values of that metric on a target individual. We quantify the effects of the degree of population-level heterogeneity and the strength of the serial correlation between observations and show that these effects are different across the 3 scenarios. We provide equations and graphical representations showcasing the issues and results as well as possible extensions of the approaches taken. Our studies should motivate and inform data collections and study designs meant to enhance precision medicine research and clinical practice.

## BACKGROUND

Precision medicine research and practice require an in-depth knowledge of a target individual’s health status, degree of disease susceptibility, health trajectory, and likely response to interventions meant to prevent an illness, alleviate a symptom or treat a disease. A good question is at what resolution data would need to be collected to obtain this knowledge, and this can be very context dependent. For example, this resolution should be tied to the nature of the measurements needed (e.g., molecular, physiologic, or clinical) or the time frame during which longitudinal data should be collected. Data gathered on other individuals could be helpful in this light but again raises questions about resolution. For example, if it is known that there are only two groups of individuals that exhibit differential response to an intervention (as opposed to each individual responding in unique way), or that likely differ with respect to susceptibility to a disease (say based on genotype at a single locus), then data from other individuals who not only have similar profiles as the target individual but have also been assessed for their response to interventions or degree of susceptibility could inform the most likely response or level of susceptibility of the target individual (i.e., by being part of the same, e.g., genotypic subgroup as the target individual). In this way, focused data collections beyond what is needed to identify subgroup membership for the target individual might not be completely necessary to determine what is needed to make clinical decisions about that target individual.

In the absence of *a priori* knowledge about the resolution needed for population-based studies to be informative for any one target individual (e.g., how many genotypic categories show differential susceptibility to a disease or response to an intervention?), one could search for homogenous subgroups of individuals using baseline data collected on them who have also been, e.g., tracked for the development of diseases or tested for responses to health interventions. The baseline profile of a target individual could then be matched to these other individuals’ baseline profiles within the subgroups. One could then infer that the target individual’s likely trajectory or intervention response would be similar to the others in their subgroup. This strategy is consistent with the identification of digital twins or the use of synthetic controls to make claims about the intervention response or health trajectory of a target individual.[1–3] If each individual has a unique health trajectory or intervention response profile, however, then reliance on population data to inform a recommendation about an intervention for a target individual would not be as useful as longitudinal data on that target individual. Thus, the degree of reliance on data collected on the target individual vs. data collected on other individuals (i.e., the population level data) to draw inferences about a target individual’s health status and health trajectory is an important issue in the execution of precision medicine research and clinical practice.

Consider that if one knew, for example, how many longitudinal data points need to be collected on an individual before a reliable prediction of their health status, health trajectory, or deviation from health can be inferred, with or without the support of other individuals’ data, then more informed cohort, single case experimental designs (SCEDs) and digital twin/synthetic control studies could be pursued.[4, 5, 1–3, 6] In addition, clinical practices seeking to optimize an individual’s health or treatment success could gather enough necessary individual or population data to make more informed claims about that individual’s health trajectory and likely intervention benefit. Studies by McIntosh and colleagues have shown the importance of longitudinal data collected on individuals to make claims about the subclinical health status of a target individual by exploring the use of personalized, as opposed to population study derived common, thresholds to identify individuals with likely cancerous lesions.[7, 8] Basically, the authors compared the use of personalized thresholds based on historical data on a target individual to population-level informed common or universal thresholds for detecting cancer based on CA-125 values. They found that by assigning personal thresholds to each individual on the basis of their historical longitudinal CA-125 values, rather than relying on population CA-125 data and thresholds, they could not only more reliably detect the presence of ovarian cancer but also capture ovarian cancer earlier.[7, 8]

We consider three basic precision medicine scenarios exploring the reliance on a target individual’s longitudinal data vs. population data: 1. Establishing an average or baseline health metric value for a target individual against which future observations of that metric can be contrasted; 2. Estimating a target individual’s trajectory over time by linear regression (including both the y-intercept and the slope terms) and predicting a single future value of a health metric from legacy longitudinal data; and 3. Deciding whether a newly observed value obtained on a target individual deviates from that individual’s legacy longitudinal values, in terms of both statistical significance and the percent change represented. This third scenario is similar to the setting discussed by McIntosh and colleagues. However, we expand their models and insights by considering the consequences of serial correlation between the longitudinal observations and provide greater focus on the impact of the overall inter-individual heterogeneity in these three scenarios. Others have considered similar issues but have not consolidated data, results and insights across different settings, but have rather focused on a single setting despite obvious connections among different settings and statistical modeling constructs used.[9] We first provide a basic modeling framework for our analyses and then show how this framework can lead to closed form equations that can be used to address questions about the reliance on a target individual’s longitudinal data on a health metric relative to population data on that metric for each of the 3 scenarios of interest. We then consider the application of these closed form equations to showcase the practical reliance on individual data vs. population data as a function of the number of longitudinal measurements made on an individual, the level of interindividual heterogeneity, and the strength of the serial correlation between observed values of a health metric. We validate the use of the closed form equations with simulation studies. We end with a discussion of the findings as well as their implications, limitations, and areas for future research.

## METHODS

### The Basic Model

We assume a simple linear model accounting for inter-individual variation and serial correlation between the observed values of a health metric collected longitudinally on a target individual as well as other contrasting or ‘control’ individuals. We make the assumption that there are uniform time intervals between longitudinal data points. Serial correlation between these data points is modeled as a simple autoregressive process of order 1 (AR(1)). Let *X_ij_* indicate the observed value of a health metric for control individual *i* (*i=1,…,N*) at indexed time point *j* (*j=1,…,n*) that can be modeled as:

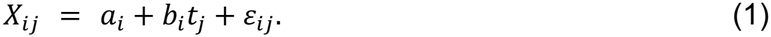

Where *ε_ij_* is the normally distributed residual for individual *i* at time point or occasion *j*, whose governing parameters are discussed below, and the terms *a_i_* and *b_i_* reflect individual *i’*s intercept and slope, respectively, which capture that individual’s possibly unique trajectory. These terms are assumed to be drawn from a bivariate normal distribution reflecting inter-individual variation among the individual y-intercepts and slopes in the population at large:

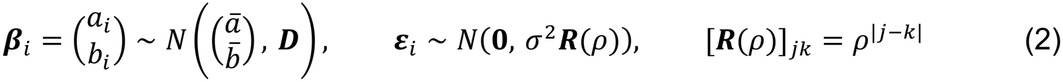

where *ā, b̄* are the population mean intercept and slope, estimated from data on all control individuals; *D* = the 2 × 2 between-individual covariance matrix of ***β****_i_*; ***ε****_i_* is the vector of residuals for estimated values of the observations from the regression *; σ²* = the within-individual residual variance of the observations, *ε_ij_*; ***R***(*ρ*) is the *n × n* AR(1) correlation matrix of those residuals; and *ρ* is the lag-1 serial correlation between longitudinal data points collected over time (0 ≤ ρ < 1). Equations 1 and 2 reflect a standard mixed model that can be fit to data to estimate various parameters, make predictions, or evaluate the significance of deviations of individual data points. Parameters can be estimated by fitting the model via Restricted Maximum Likelihood estimation methods (e.g., using the lme and nlme modules in R[10, 11]).

Equations 1 and 2 model inter-individual variation and covariation in the intercepts and slopes through the matrix ***D***. ***D*** is diagonal, so that the individual’s y-intercept, *a_i_* and rate of change or slope, *b_i_*, are independent across the population:

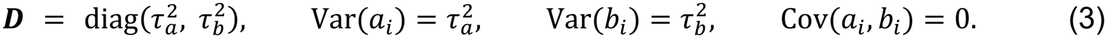

Note that if *τ_b_* = 0 then the model in equations 1, 2, and 3 removes the random slope parameter and hence any assumed inter-individual variation in the slope entirely, which is consistent with the model developed by McIntosh et al. (2002) and Drescher et al. (2013). As *τ_b_* increases, the individuals’ trajectories become more distinct and the population mean slope *b̄* becomes a poor indicator of any particular individual’s slope. Two important summary quantities can be defined from the components of equations 1, 2, and 3:

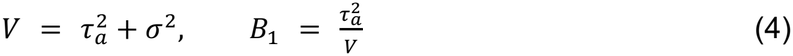

These quantities can inform an assessment of the reliance in a target individual’s longitudinal data vs. population data in the three scenarios of interest since they capture the variation in the y-intercepts and the fraction of that variation attributable to inter-individual heterogeneity, respectively.

### Scenario 1: Establishing an Individual’s Baseline Values

The information (in a formal sense), or ‘effective number of observations’ provided by a target individual’s longitudinal observations towards the estimation of that individual’s mean (or baseline) level of a health metric has the simple closed form:

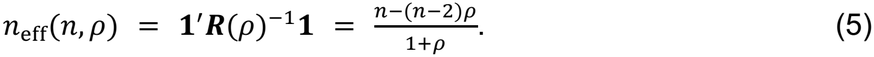

Thus, *n* correlated observations are worth *n*_eff_ completely independent or uncorrelated observations. *n*_eff_ grows linearly in *n* with slope (1 − *ρ*)/(1 + *ρ*), so serial correlation reduces the rate at which observations accumulate information, and collapses to 1 for any n as *ρ* → 1, which makes sense, since, if all the observations were perfectly correlated, they would amount to a single observation. Thus, serial correlation between longitudinal data points reduces their effectiveness for establishing the mean or baseline value for an individual. This could compromise a comparison with other individuals’ values for making diagnoses or comparative claims about the health of that individual. Equation 5 can be easily used to determine the reliance (or reliance weight) of these observations, as opposed to population data, for establishing a target individual’s mean or baseline value:

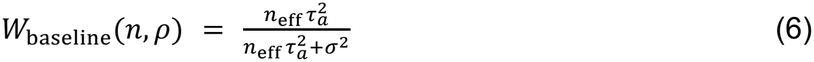

Equation 6 is the parametric empirical Bayes shrinkage factor described by McIntosh et al. (2002).[7]

### Scenario 2a: Assessing Individual Trajectories

Obtaining a similar measure to equations 5 and 6 for exploring the reliance weights for a target individual’s trajectory and predicted future values requires accommodating uncertainty in both the y-intercept and slope. This can be achieved by formulating an information matrix, ***M*** = ***Z***^′^***R***(*ρ*)^−1^***Z***, where ***Z*** is the *2 x n* design matrix for the target individual’s data, with the first column being all 1s and the second column being the time points at which observations were made on the target individual. ***M*** captures uncertainty in y-intercept and slope values. Making the assumptions that there are *m* = *n* − 1 uniform intervals between the *n* longitudinal observations and that the time points have been centered simplifies the construction of ***M*** (i.e., the average of the recorded points in time at which observations or values of the metric of interest have been collected has been subtracted from each individual data collection point in time). As discussed later the assumption of uniform time intervals needs justification or modification to accommodate more realistic scenarios but we make this assumption here for illustrative purposes. The entries, *M_ij_*, of the information matrix are:

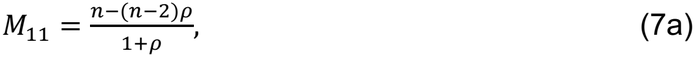

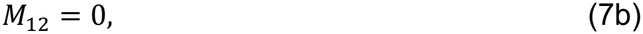

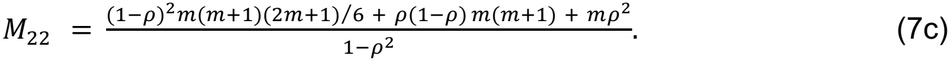

Thus, by assuming centered, uniform time intervals between observations, the y-intercept and slope term are independent (i.e., *M*_12_ = *M*_21_ = 0). Equation 7a is equivalent to equation 5, which is intuitive since estimating a y-intercept value (an initial or basal level of a metric) for an individual comes with the same uncertainty and dependence on serial correlation between the observations as estimating an overall mean baseline level of a health metric. Thus, the reliance weight, for a target individual’s observed values vs. population values for estimating an intercept term is the same as that for estimating that individual’s mean baseline value:

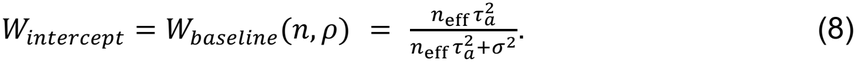

A weight similar to equations 6 and 8 for estimating the joint y-intercept and slope parameters for an individual can be derived as a 2 x 2 matrix ***W***, which is diagonal since

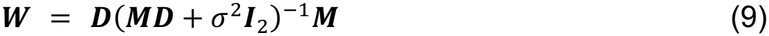

Where ***I***_2_ is a 2 x 2 identity matrix. Extracting weights for each parameter will lead to equation 8 for the y-intercept and for the slope:

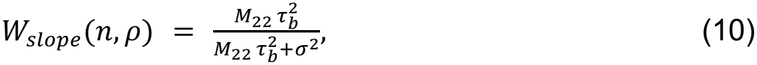

What is important in equation 10 is that it emphasizes inter-individual variation in slopes, *τ_b_*, which makes sense since if all the slopes are similar then leveraging data from other individuals to make claims about any one individual is intuitive. An additional metric, the posterior covariance of the regression parameters, can be used to extract information from the model: ***V***_post_ = (***I***_2_ − ***W***)***D***. Obviously, for an individual’s longitudinal data points to shed light on their trajectory, they need to have more than 1 data point. In addition, reliance on an individual’s observations is governed by the ratio 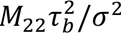, so a health metric with small *τ_b_* needs proportionally more observations to differentiate any one individual’s trajectory from another’s.

### Scenario 2b: Predicting an Individual’s Future Health Marker Values

For making predictions, an individual’s intercept term is important. For example, depending on how steep an individual’s slope is, if they have large values to begin with they may be expected to exhibit larger values at later time points than individuals who started with lower values. This complicates the use of centering the time points because centering may conflict with a model for how far out in time a predicted value is relative to historical values for an individual. We model the predicted time point as occurring at time *t_ne_*_w_ = 0 with the individual’s historical observed longitudinal values becoming negative integers with the last observed value, *t_n_*, being *g* time units from *t_ne_*_w_ such that ***t*** = [*t*_1_, *t*_2_,…, *t_n_*] = [−(*g* + *n* − 1), −(*g* + *n* − 2),…, −*g*]. To explore reliance on an individual’s observed values relative to population values for making predictions, the covariance matrix of the individual’s observed historical values, **Σ**, and the covariance of the value being predicted and the historical values, ***c***, are needed. Assuming ***Z*** = [**1 *t***] is the *n x 2* design matrix of an individual’s regression data (with ***t*** appropriately coded as negative integers) and ***z*** = (1, *t_new_* = 0) then:

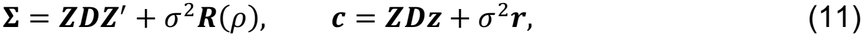

where ***r*** = (*r_j_* = *ρ*^*g*+*n*−*j*^); *j* = 1,…, *n*. The prediction error variance (PEV) associated with making a prediction about an individual’s future data point value *g* units from the last observed data point on that individual is:

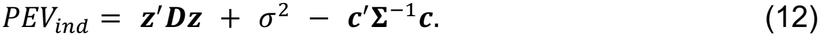

The population-level PEV relies on only the population mean trajectory, so it implicates only the marginal variance at the predicted time:

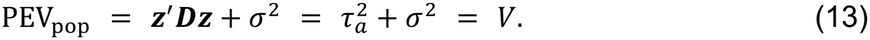

The relative prediction error reduced by relying on an individual’s data to make predictions about their values is:

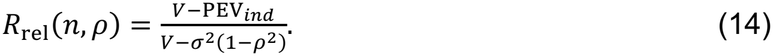

*PEV_ind_* decreases monotonically in *n* no matter what values of *τ_b_* and *ρ* are, but increases with the further in time, *g*, the predicted time point *t_new_* is relative to the last observed value on the target individual.

### Scenario 3: Assessing the Outlying Nature of an Individual’s Future Observations

To frame the third scenario, assume that a new observed value, *x_new_*, at a time *t_new_*, is flagged as clinically significant if it exceeds the individual’s own predicted value, *x_pred_* at that time by a fractional margin *p*. On the log scale this is an additive shift, so the test statistic *T* = log(*x_new_*) − log(*x_pred_*) has variance equal to *PEV_ind_*, and the minimal deviant change (MDC) detectable at one-sided false-positive rate *α* is:

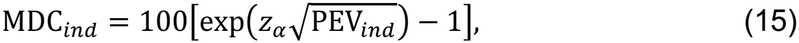

where *z_α_* is the critical z-score from the standard normal distribution curve where the area in the right tail equals α. The population-based MDC simply replaces PEV*_ind_* with PEV*_pop_* = *V* in equation 15.

## RESULTS

The results of the application and interpretation of the equations above for each of the three chosen scenarios, as well as simulation studies to validate and explore their practical application, are discussed in isolation below. However, we first provide a simulation-based assessment of the overarching model outlined in equations 1-4 as well as some of the basic metrics derived from them in equations 5-15 that reflect the weight given to a target individual’s longitudinal data relative to population data in each scenario – which we refer to as ‘reliance weights’ going forward.

### Empirical Assessment of the Overarching Model

To validate and explore the overall model provided in equations 1-4, we simulated 150 cohorts of individuals that included 150 individuals each with measurements made on them at 8 equally spaced time points. The simulated cohorts were generated under different parameter values provided in equations 1-4, including the components of ***D*** (equation 3), that is, 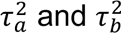, which govern the intra- and inter-individual variation in the health metric of interest, as well as *σ*^2^ and *ρ*, which reflect the overall noise in any measurement and the serial correlation between observed values of the metric of interest, respectively. These parameters will not typically be known *a priori* and therefore would have to be estimated from data. To give the simulations a practical foundation, we fixed parameters not of immediate interest to values consistent with the studies of CA-125 by McIntosh, Drescher and colleagues [7, 8]. Thus, B₁ = 0.81, which reflects the fraction of total variance reflecting inter-individual variation in the mean baseline-levels (equation 4); V = 0.232, which reflects the total variance of a single log-scale observation about the individual’s own trajectory plus the between-individual level spread (note: V = τ_a² + σ² from equation 4); τ_a² = 0.18792, which is the between-individual variance of the baseline level or y-intercept derived as B₁ · V (equation 3); σ² = 0.04408, which is the within-individual residual variance (equation 4; derived as (1 − B₁) · V; τ_b = 0.05, which is the between-individual standard deviation of the slope (equation 3); *μ̄* = 2.33 which is the population mean level of the health metric of interest on the log scale consistent with CA-125 study by Drescher et al.[8] *β̄*= 0 is the population mean slope fixed at 0.0 throughout since our model has no population-level drift, so any trend in the data is individual-specific; Δ = 1 is the gap or spacing between consecutive observation occasions, in screening intervals (scenarios 2 and 3). Δ is fixed at 1.0 for all analyses; α = 0.025 is the one-sided false-positive rate at which every detection rule (for scenario 3) is calibrated. We also assume a time origin for the longitudinal observations that is anchored at the occasion being predicted (Scenarios 2–3) or centered on the observation time window (Scenarios 1–2 for coefficient estimation).

The 150 simulated cohorts were generated under different assumptions about the serial correlation, *ρ*, and the number of longitudinal data points, *n*, collected on a target individual to be studied to explore reliance weights and other measures. A random intercept and slope model with AR(1) residuals was then fit to the simulated data by Restricted Maximum Likelihood (REML) using the nlme/lme R module.[10, 11] Interest was in the agreement between the theoretical or generating weight or reliance weight measures for the mean baseline and y-intercept (equations 6 and 8) and the slope (equation 10) and the estimated weight measures. Estimated reliance weight measures were computed for a single random individual’s data relative to the other 149 individuals’ data.

Figure 1 provides a graphical summary of the results of the theoretical vs. simulation-based estimates comparison. There is general agreement between the theoretical and estimated weights, especially for *ρ* = 0.0-0.6 for both the intercept and slope. The number of longitudinal observations increases the weight given to a target individual’s data vs. other individuals’ data in estimating that individual’s y-intercept and slope parameters. However, at *ρ* = 0.9 the intercept reliance weight is more difficult to recover reliably (mean 0.70 against a true 0.82 with a cross-cohort standard deviation (sd) of 0.27), while the slope weight is recovered more reliably (0.37 against 0.37, sd of 0.056). An explanation for this is that within-individual trajectories with large serial correlation between longitudinal values can be difficult to distinguish from variations or shifts in the y-intercept parameter alone, so *τ*_a_^2^ and *σ*^2^ become less identifiable and hence make it more difficult to estimate the individual y-intercepts reliably; However, this phenomenon does not really affect the slope, which reflects change values over time (i.e., a trajectory) not necessarily what the exact initial values were that started the trajectory. The differential influence of serial correlation on the reliance on a target individual’s observation in the three different scenarios is an important issue as discussed below.

**Figure 1.**
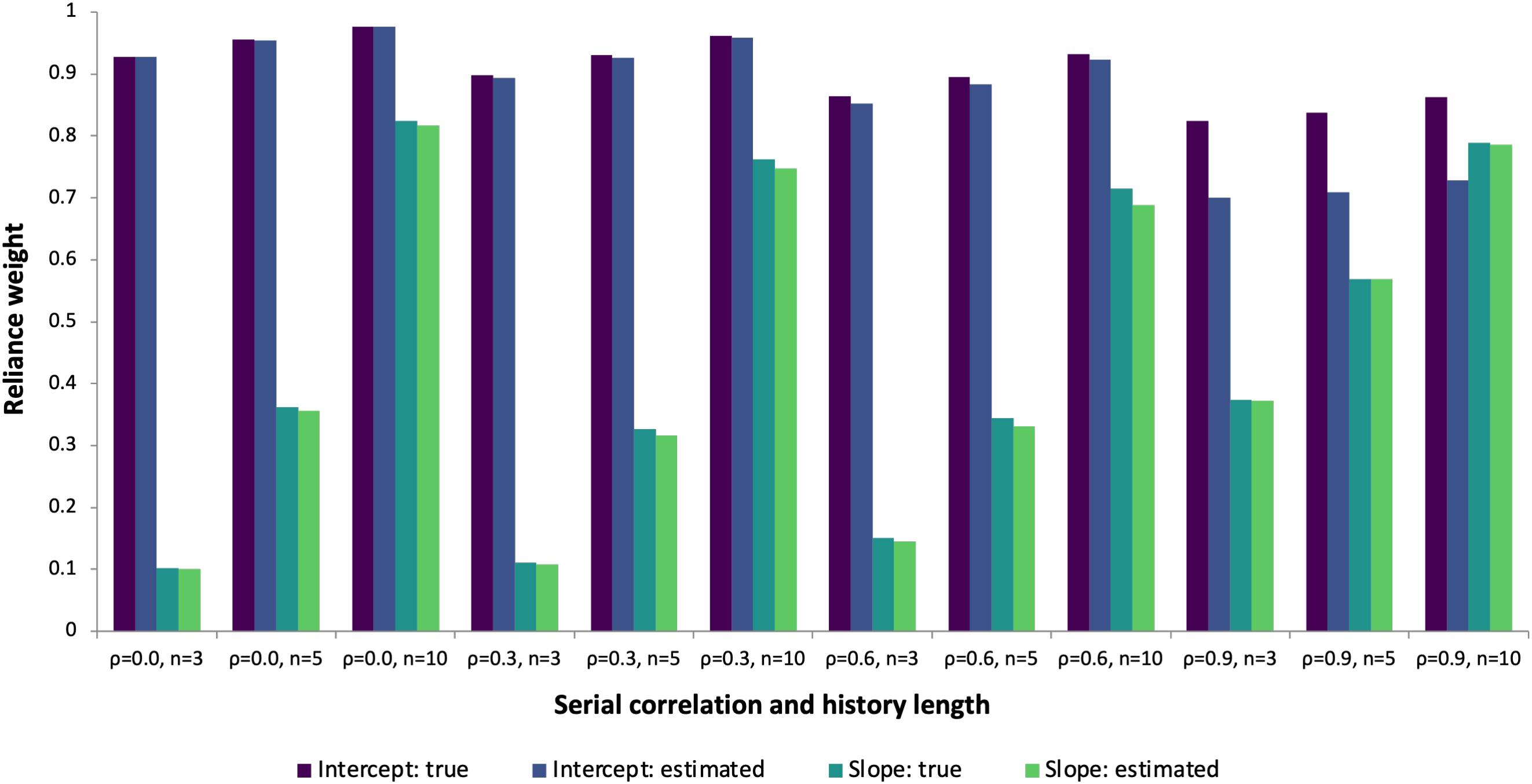
Y-intercept and slope reliance weights on a target individual’s data relative to population data estimated from Restricted Maximum Likelihood (REML) variance components models (equations 1-4) fit to 150 simulated cohorts made up of 150 individuals each compared to theoretical values computed via equations 8 (equivalent to 6) and 10. *ρ* is the serial correlation and *n* is the number of equally spaced longitudinal observations on a target individual.

### Scenario 1: Establishing an Individual’s Baseline Values

The upper part of Figure 2A plots the reliance weight, W_baseline_ (equation 6; referred to as ‘Level’ in Figure 2A), against *n*, the number of equally spaced longitudinal data points collected on a target individual used for estimating a baseline mean level of a health metric for the target individual. Figure 2A also considers different assumed AR(1) serial correlation strengths between the data points, *ρ* = 0.0, 0.3, 0.6, 0.9. It is clear that serial correlation between the individual’s data points reduces the weight given to the individual’s data points vs. weight given to the population data but does not really compromise the overall reliance on the individual’s data (>80% in all settings) nor the very intuitive fact that there is a greater reliance on the target individual’s data as more data are collected on that individual (e.g., with greater than 10 observations, the reliance weight is > 90% for all but *ρ* = 0.9).

**Figure 2.**
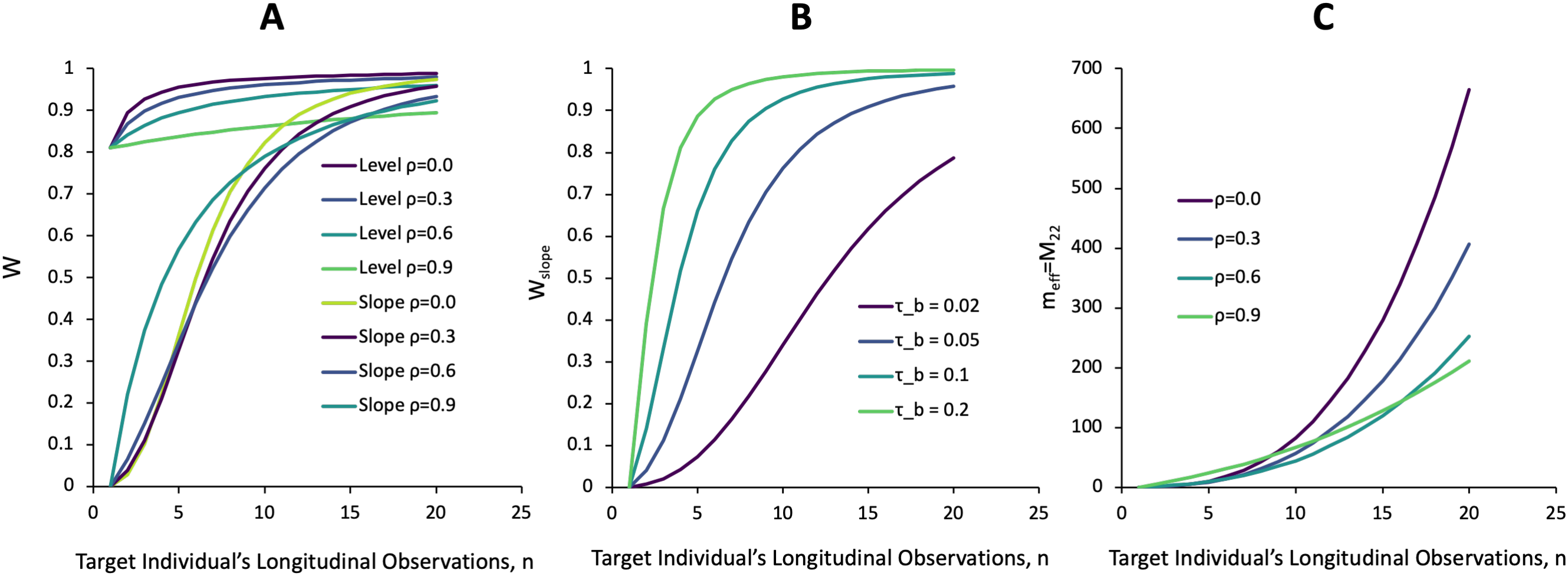
Weights reflecting the reliance on a target individual’s data relative to population data (equations 6, 8 and 10) for estimating a baseline mean value (or y-intercept) and a slope as a function of the number of equally spaced longitudinal observations, *n*, on the target individual and AR(1) serial correlation strength, *ρ*, between them. (A) W_baseline_ = W_intercept_ and W_slope_ defined in equations 6, 8 and 10 (y-axis) plotted against *n* (x-axis) for different assumed serial correlation strengths with all other parameters fixed. (B) W_slope_ defined in equations 10 (y-axis) plotted against *n* (x-axis) assuming different levels of inter-individual variation in slopes, τ*_b_*, within the population, with all other parameters fixed. (C) *m_eff_* = *M_22_* from equation 7c which gives the effective information provided by *n* serially correlated observations (m_eff; y-axis) plotted against *n*, for different assumed serial correlation strengths, *ρ*, with all other parameters fixed.

To further explore W_baseline_ and related reliance weight constructs, we simulated data according to equations 1-4 with different parameter assumptions and then fit a mixed model to the simulated data to assess the consistency of the closed form equation (equation 6 and related metrics) and those estimated from the simulated data. We simulated 4,000 individuals with 21 equally spaced longitudinal data points assuming four different AR(1) serial correlation strengths between the observations, *ρ* = 0.0, 0.3, 0.6, 0.9. For every longitudinal data length *n*, a target individual’s true baseline level was estimated in three ways: by the population mean alone, by the unweighted mean of their own observations, and by the empirical-Bayes (eBayes) weighting of the two from equation 6 (i.e., W_baseline_ from equation 6). The results are provided in Table 1.

**Table 1.** Error in recovering the individual’s true baseline level based on 4,000 simulations per row.

| **rho** | **n** | **W theory** | **MSE population** | **MSE own mean** | **MSE shrunk** | **MSE theory** |
|---|---|---|---|---|---|---|
| 0.0 | 1 | 0.8100 | 0.1980 | 0.0433 | 0.0356 | 0.0357 |
| 0.0 | 3 | 0.9275 | 0.1980 | 0.0143 | 0.0133 | 0.0136 |
| 0.0 | 5 | 0.9552 | 0.1980 | 0.0086 | 0.0082 | 0.0084 |
| 0.0 | 10 | 0.9771 | 0.1980 | 0.0043 | 0.0042 | 0.0043 |
| 0.0 | 20 | 0.9884 | 0.1980 | 0.0022 | 0.0022 | 0.0022 |
| 0.3 | 1 | 0.8100 | 0.1921 | 0.0427 | 0.0357 | 0.0357 |
| 0.3 | 3 | 0.8985 | 0.1921 | 0.0207 | 0.0187 | 0.0191 |
| 0.3 | 5 | 0.9308 | 0.1921 | 0.0140 | 0.0130 | 0.0130 |
| 0.3 | 10 | 0.9614 | 0.1921 | 0.0077 | 0.0074 | 0.0072 |
| 0.3 | 20 | 0.9795 | 0.1921 | 0.0040 | 0.0039 | 0.0038 |
| 0.6 | 1 | 0.8100 | 0.1944 | 0.0436 | 0.0353 | 0.0357 |
| 0.6 | 3 | 0.8648 | 0.1944 | 0.0301 | 0.0261 | 0.0254 |
| 0.6 | 5 | 0.8950 | 0.1944 | 0.0230 | 0.0207 | 0.0197 |
| 0.6 | 10 | 0.9327 | 0.1944 | 0.0146 | 0.0136 | 0.0127 |
| 0.6 | 20 | 0.9608 | 0.1944 | 0.0080 | 0.0078 | 0.0074 |
| 0.9 | 1 | 0.8100 | 0.1821 | 0.0446 | 0.0351 | 0.0357 |
| 0.9 | 3 | 0.8249 | 0.1821 | 0.0406 | 0.0325 | 0.0329 |
| 0.9 | 5 | 0.8377 | 0.1821 | 0.0377 | 0.0306 | 0.0305 |
| 0.9 | 10 | 0.8627 | 0.1821 | 0.0325 | 0.0271 | 0.0258 |
| 0.9 | 20 | 0.8950 | 0.1821 | 0.0247 | 0.0214 | 0.0197 |

**Key**: rho = assumed serial correlation ρ; n = number of the individual’s own observations used to estimate a baseline; W theory = reliance weight predicted by equation 5; MSE population = empirical error in recovering the individual’s true level using the population mean, ā, alone (no individual data); MSE own mean = empirical error using the unweighted mean of the individual’s own observations (no population information); MSE shrunk = empirical error of the empirical-Bayes using individual and population data; MSE theory = analytic posterior variance, ***V***<sub>post</sub>.

Obviously, the population mean ignores the possible uniqueness of a target individual entirely as reflected in the consistently large mean squared error (‘MSE population’) of the population mean-based estimates of the target individual’s baseline levels.

Estimates based on the individual’s data are of course better but the difference from the true values is negatively affected by serial correlation (‘MSE own mean’) and expectedly noisy with a small *n*. The advantage of the weighted eBayes measure, W_baseline_ (‘MSE shrunk;’ Table 1), is largest exactly where individual-based estimates are most problematic: small *n*. Thus, in estimating an individual’s baseline level of a health metric, the reliance weight is great: a single prior observation already provides 81% of the weight, 3 observations provide 90% and 10 provide 96% at *ρ* = 0.3. In addition, health metrics with high inter-individual variability do not require many observations to establish a usable personal baseline. Serial correlation negatively impacts this, but does not completely eliminate this phenomenon, and its effect is bounded; e.g., at *ρ* = 0.9 twenty observations are worth only two independent observations.

### Scenario 2a: Assessing Individual Trajectories

The model outlined in equations 1-4 assumes that y-intercept and slope are independent (equations 7a-7c). Given this, W_baseline_ = W_y-intercept_ (equation 8) and therefore we focus on W_slope_ and compare its behavior to W_y-intercept_. Figure 2A provides a plot of the relationship of W_y-intercept_ and W_slope_ vs. *n* for *ρ* = 0.0, 0.3, 0.6, 0.9 with other parameters fixed to values discussed in the previous section. W_slope_ is exactly zero at *n* = 1 since a slope cannot be estimated from a single value and reaches 0.5 only near *n* = 7. Unlike estimating a y-intercept or mean baseline value, serial correlation can have a positive influence on W_slope_. For example, W_slope_ starts at zero and climbs slowly for ρ = 0.9, but it surpasses W_y-intercept_ in value at *n* = 16. Figure 2B plots W_slope_ against *n* for assumed *τ_b_* = 0.02, 0.05, 0.10 and 0.20, and suggests that the greater inter-individual variation in slope values, *τ_b_*, the more reliance on a target individual’s data points to estimate their slope. In addition, fewer observations (i.e., smaller *n*) are needed to reliably estimate that slope; e.g., the number of observations needed for slope reliance to reach one half falls from 13 at *τ_b_* = 0.02 to 3 at *τ_b_* = 0.20 and the *n* needed for the slope reliance weight to reach 0.5 is for *τ_b_* = 0.02, n = 13; *τ_b_*= 0.05, n = 7; *τ_b_*= 0.10, n = 4; and *τ_b_*= 0.20, n = 3. Figure 2C plots the information or the effective number of observations (equation 7C) to estimate a target individual’s slope against *n* for different serial correlation strengths. Figure 2C shows that the serial correlation effect on the information provided by an individual’s longitudinal observations to estimate that individual’s slope is not monotone. This raises questions about how to accommodate serial correlation in studies of individual trajectories as discussed later.

To further explore reliance weights and their derivation in equations 7-10, we simulated 3,000 individuals based on assumed values of the serial correlation strength, *ρ*; *τ_b_* = 0.05, the between-individual slope standard deviation from equation 3, and *n*, with other parameters fixed as before. For each of the 3,000 simulated individuals we fit ordinary least squares (OLS) regression models to their data alone, and both y-intercept and slope coefficients were summarized by averaging and then used to shrink individual estimates toward the population values using equations 8-10. Table 2 provides the results comparing *W*_intercept_ and *W*_slope_ from equations 8 and 10 with MSEs for the estimate of y-intercept (‘int’) and slope (‘slope’) using only the target individual’s data (‘MSE int own’ and ‘MSE slope own’) and the empirical bayes shrinkage estimator (‘MSE ind shrunk’ and ‘MSE pop shrunk’). We also compared these MSE values with MSE value obtained from reliance only on the population data (‘MSE slope pop’; i.e., using the average slope across the 3,000 individuals instead of each individual’s estimated slope).

**Table 2:** Error in recovering an individual’s true regression coefficients (*τ_b_* = 0.05) based on 3,000 simulations per row.

| **rho** | **n** | **W intercept** | **W slope** | **MSE int own** | **MSE int shrunk** | **MSE slope own** | **MSE slope shrunk** | **MSE slope pop** |
|---|---|---|---|---|---|---|---|---|
| 0.0 | 3 | 0.9275 | 0.1019 | 1.7938 | 1.5443 | 0.0220 | 0.0022 | 0.0024 |
| 0.0 | 5 | 0.9552 | 0.3619 | 0.2898 | 0.2646 | 0.0044 | 0.0016 | 0.0024 |
| 0.0 | 10 | 0.9771 | 0.8239 | 0.0202 | 0.0193 | 0.0005 | 0.0004 | 0.0024 |
| 0.0 | 20 | 0.9884 | 0.9742 | 0.0022 | 0.0022 | 0.0001 | 0.0001 | 0.0024 |
| 0.3 | 3 | 0.8985 | 0.1108 | 1.6880 | 1.3665 | 0.0204 | 0.0022 | 0.0025 |
| 0.3 | 5 | 0.9308 | 0.3265 | 0.3336 | 0.2907 | 0.0051 | 0.0017 | 0.0025 |
| 0.3 | 10 | 0.9614 | 0.7629 | 0.0332 | 0.0309 | 0.0008 | 0.0006 | 0.0025 |
| 0.3 | 20 | 0.9795 | 0.9584 | 0.0039 | 0.0039 | 0.0001 | 0.0001 | 0.0025 |
| 0.6 | 3 | 0.8648 | 0.1506 | 1.1863 | 0.8898 | 0.0142 | 0.0022 | 0.0025 |
| 0.6 | 5 | 0.8950 | 0.3441 | 0.3438 | 0.2767 | 0.0049 | 0.0016 | 0.0025 |
| 0.6 | 10 | 0.9327 | 0.7151 | 0.0463 | 0.0410 | 0.0011 | 0.0007 | 0.0025 |
| 0.6 | 20 | 0.9608 | 0.9345 | 0.0080 | 0.0077 | 0.0002 | 0.0002 | 0.0025 |
| 0.9 | 3 | 0.8249 | 0.3738 | 0.3845 | 0.2666 | 0.0042 | 0.0016 | 0.0026 |
| 0.9 | 5 | 0.8377 | 0.5688 | 0.1598 | 0.1174 | 0.0019 | 0.0011 | 0.0026 |
| 0.9 | 10 | 0.8627 | 0.7896 | 0.0571 | 0.0462 | 0.0008 | 0.0006 | 0.0026 |
| 0.9 | 20 | 0.8950 | 0.9227 | 0.0253 | 0.0223 | 0.0002 | 0.0002 | 0.0026 |

**Key**: rho = serial correlation ρ; n = number of the individual’s own observations used to fit a regression; W intercept = reliance weight for the intercept (equation X); W slope = reliance weight for the slope (equation X); MSE int own = error in the intercept a\_i from the individual’s own OLS fit alone; MSE int shrunk = error in the intercept after shrinking toward the population mean ā; MSE slope own = error in the slope b\_i from the individual’s own OLS fit alone; MSE slope shrunk = error in the slope after shrinking toward the population mean slope b̄; MSE slope pop = error from using b̄ for everyone, ignoring individual data (equals τ\_b^2 by construction).

Table 2 provides insight into the practical importance of the results: at *n* = 3 a target individual’s own OLS slope has higher error than simply assigning that individual the population average slope. Thus, an individually estimated trajectory or rate of change computed from a few observations is not only imprecise but is actually worse in many instances than not relying on the target individual’s data at all. Also, the behavior of the y-intercept vs. slope estimation when focused on individual vs. population data is important. At n = 3 and *ρ* = 0.3 the shrunk intercept improves on a target individual’s own OLS by about 8%, but the shrunk slope improves on it by a factor of nine, yet the target individual’s own OLS slope estimate is still worse than simply assigning every individual the population average slope. Only by n ≈ 7 does the target individual’s own slope estimate provide more than half the weight. Thus, a monitoring program that reports individualized rates of change based on a small number of observations (e.g., <4) on specific individuals is likely reflecting natural variation or measurement noise.

The role of *τ_b_* deserves emphasis, because it is the parameter that decides whether relying on a target individual’s estimate of their slope is worth attempting at all. Equation 10 places weight on the individual’s own slope in proportion to *M*_22_*τ_b_*^2^/*σ*^2^, so the same *n* yields a very different reliance depending on how much individuals actually differ. At *ρ* = 0.3, reliance reaches one half at *n* = 13 when *τ_b_* = 0.02; and one half at *n* = 7 when *τ_b_* = 0.05, at *n* = 4 when *τ_b_* = 0.10, and at *n* = 3 when *τ_b_* = 0.20 (Figure 2B).

### Scenario 2b: Predicting an Individual’s Future Health Marker Values

To explore the impact of the use of a target individual’s longitudinal data as opposed to a reliance on population data on making reliable predictions about a future value of a data point for that individual, we studied the prediction error variance (PEV) metrics provided in equations 12 and 13 for individual and population data, respectively. We compared the closed form equations as well as their estimation via simulation studies. 4,000 individuals were simulated with longitudinal data and different serial correlation strengths, with all other parameters fixed to values discussed previously. We then explored the reliability of PEV values from the simulation values by comparing them to analytically derived values. Supplementary Figure 1 provides the results and shows excellent agreement for the assumed serial correlation levels of 0.0 and 0.6 with max |analytically derived − simulated| ∼ 0.005 across all *n, ρ* and time horizons for the predictions.

Figure 3 provides the closed form prediction error variance *PEV_ind_* (equation 12; y-axis) plotted against, *n* (x-axis), assuming different serial correlation strengths, *ρ*, for different time horizons or forecast lengths (with all other parameters fixed as before): Figure 3A considers a 1-unit forecast and Figure 3B considers a 5-unit forecast. The effect of serial correlation is favorable in that smaller error occurs on average when serial correlation strength is higher, which is intuitive since the previous observations’ correlation strength with future observations aids prediction accuracy. Figure 3C plots *PEV_ind_* against *n* for four different forecast horizons with assumed 0.0 serial correlation and all other parameters fixed. The error falls monotonically with *n* for every forecast horizon but rises with the forecast horizon for the prediction, as anticipated.

**Figure 3.**
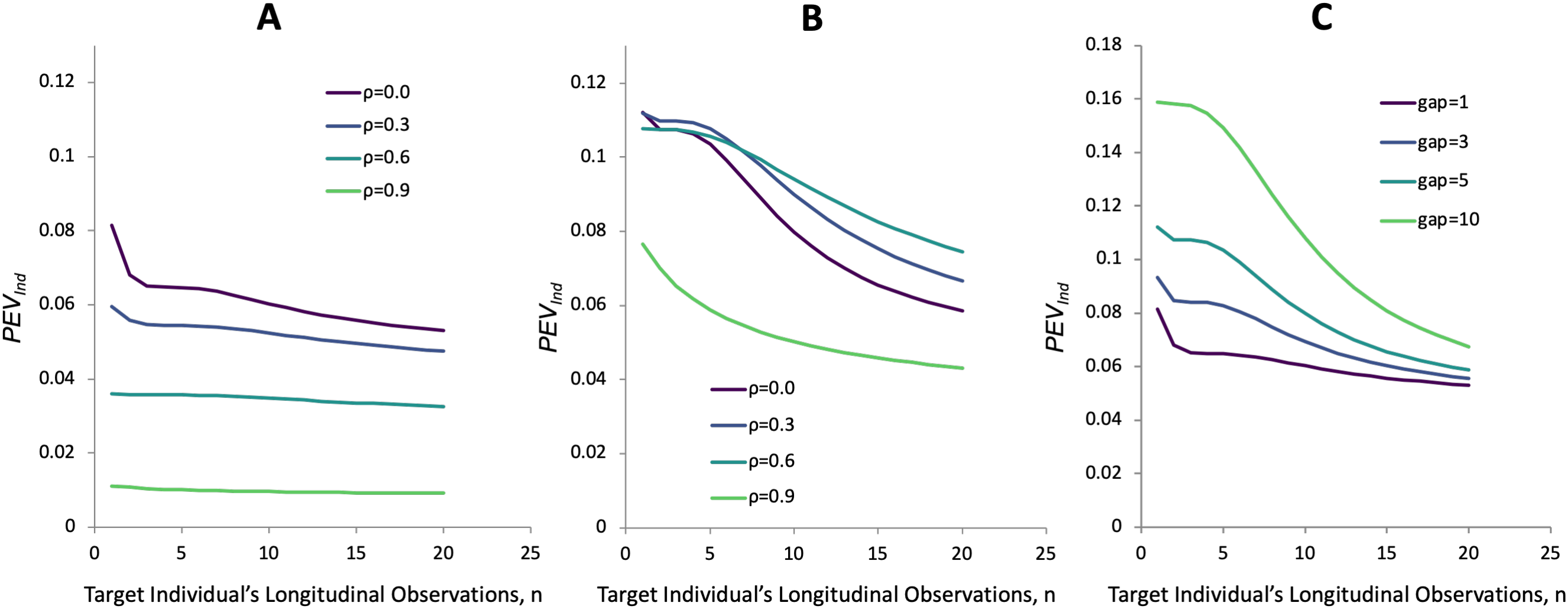
Prediction error variance *PEV_ind_* (equation 12; y-axis) plotted against the number of equally spaced longitudinal observations, *n*, on the target individual assuming different serial correlation strengths *ρ* for different forecast lengths with figure 3A considering a 1-unit forecast (see text) and figure 3B considering a 5-unit forecast. Figure 3C plots *PEV_ind_* against *n* for four different forecast horizons with assumed 0.0 serial correlation and all other parameters fixed.

Table 3 provides a comparison of *PEV_ind_* and *PEV_pop_* using simulation-based estimated values and analytically derived values. Again, 4,000 individuals were simulated per combination of *ρ* and forecast horizon *g*, with the predicted visit being the same occasion for every *n* (i.e., on a target individual for whom the prediction will be based, we assumed the historical longitudinal data simply went further back in time for greater *n*.) Table 3 suggests that the simulated prediction error matches the closed form to within 0.005 at every *n, ρ*, and time horizon, and the population rule’s empirical variance is close to its theoretical value (note: the assumed generating value of *V* (equation 4) = 0.232). *PEV_ind_* values in Table 3 (‘PEV theory’ and ‘PEV simulated’) suggest greater accuracy is obtained in predicting future values based on a target individual’s values rather than using population-based predictions (*PEV_pop_*; ‘PEV pop theory’ and ‘PEV pop simulated’ in Table 3). Again, serial correlation has a positive influence on prediction accuracy. The fraction of the population rule’s error, *PEV_pop_*, removed by using the target individual’s own longitudinal data (‘W self’) rises from 0.72 at *ρ* = 0 to 0.96 at *ρ* = 0.9 which is consistent with the better predictive performance obtained through the use of even small *n* for a target individual.

**Table 3.** Prediction error variance at a 1 temporal unit (*g* = 1) horizon based on 4,000 simulations per row.

| **rho** | **gap** | **n** | **PEV theory** | **PEV simulated** | **PEV pop theory** | **PEV pop simulated** | **W self** |
|---|---|---|---|---|---|---|---|
| 0.0 | 1 | 3 | 0.0651 | 0.0645 | 0.2320 | 0.2282 | 0.7194 |
| 0.0 | 1 | 5 | 0.0647 | 0.0641 | 0.2320 | 0.2282 | 0.7211 |
| 0.0 | 1 | 10 | 0.0603 | 0.0596 | 0.2320 | 0.2282 | 0.7402 |
| 0.0 | 1 | 20 | 0.0530 | 0.0537 | 0.2320 | 0.2282 | 0.7717 |
| 0.3 | 1 | 3 | 0.0546 | 0.0552 | 0.2320 | 0.2268 | 0.7645 |
| 0.3 | 1 | 5 | 0.0544 | 0.0552 | 0.2320 | 0.2268 | 0.7653 |
| 0.3 | 1 | 10 | 0.0524 | 0.0533 | 0.2320 | 0.2268 | 0.7743 |
| 0.3 | 1 | 20 | 0.0475 | 0.0484 | 0.2320 | 0.2268 | 0.7952 |
| 0.6 | 1 | 3 | 0.0357 | 0.0350 | 0.2320 | 0.2354 | 0.8462 |
| 0.6 | 1 | 5 | 0.0357 | 0.0350 | 0.2320 | 0.2354 | 0.8463 |
| 0.6 | 1 | 10 | 0.0348 | 0.0344 | 0.2320 | 0.2354 | 0.8502 |
| 0.6 | 1 | 20 | 0.0326 | 0.0326 | 0.2320 | 0.2354 | 0.8594 |
| 0.9 | 1 | 3 | 0.0104 | 0.0106 | 0.2320 | 0.2320 | 0.9550 |
| 0.9 | 1 | 5 | 0.0100 | 0.0102 | 0.2320 | 0.2320 | 0.9567 |
| 0.9 | 1 | 10 | 0.0096 | 0.0097 | 0.2320 | 0.2320 | 0.9588 |
| 0.9 | 1 | 20 | 0.0092 | 0.0093 | 0.2320 | 0.2320 | 0.9605 |

**Key**: rho = serial correlation ρ; gap = forecast horizon in constant units between observation times; n = number of the individual’s own observations preceding the gap; PEV theory = analytic prediction error variance from equation X; PEV simulated = empirical squared error of the BLUP against the realized future value; PEV pop theory = analytic error variance of the population-referenced rule from equation X. PEV pop simulated = empirical squared error of the population rule. W self = fraction of the population rule’s error removed by using own data, 1 - PEV/PEV\_pop, i.e. Eq. 9 over Eq. 9b.

### Scenario 3: Assessing the Outlying Nature of an Individual’s Future Observations

To explore reliance on a target individual’s longitudinal data as opposed to population level data in assessing the statistical significance of a deviation of a future value that is one time gap unit in the future from the legacy or baseline values for that target individual, we used simulation studies and the constructs surrounding the derivation of equation 15. Equation 15 provides a formula for the minimal detectable change (MDC) for an assumed type 1 error rate given the use of either *PEV_ind_* (equation 12) or *PEV_pop_* (equation 13), which can be compared for their performance. We generated 20,000 simulated individuals who exhibited no change in a future value (i.e., under the null hypothesis of no significant deviation of a future value from legacy or baseline values) and 20,000 simulated individuals with a true +50% deviant value from legacy values assuming different serial correlation strengths, *n*, with all other parameters fixed as before. Note that both the individual-referenced (i.e., use of *PEV_ind_* in equation 15) and population-referenced rules (i.e., use of *PEV_pop_* in equation 15) were calibrated empirically to the same 2.5% false-positive rate on the data from individuals generated under the null, so the comparison is robust.

Supplementary Figure 2 and Table 4 provide the results, with Table 4 comparing the power to detect a 50% change using *PEV_ind_* (‘Power ind’) and *PEV_pop_* (‘Power pop’) as well as providing the MDC value using *PEV_ind_* based on the simulation results (‘MDC ind (emp)’) and equation 15 (‘MDC ind (theory)’) as well as the MDC using *PEV_pop_* based on the simulation results (‘MDC pop (emp)’). Supplementary Figure 2 shows the clear value of relying on a target individual’s data with greater and greater *n* for detecting a deviant value. Supplementary Figure 2 also shows the pronounced role serial correlation has in detecting a deviation. Table 4 suggests that the individual-referenced rule performs better at every *n* and *ρ*, and its advantage increases sharply with serial correlation. Thus, the gain from the use of a baseline established from a target individual’s data is appreciable. A population-referenced rule at a 2.5% false-positive rate cannot detect, on average, a change below 157% in the assumed setting, because its null distribution must accommodate between-individual variation. One data point or observation on the target individual brings this to 75% at *ρ* = 0, 5 to 65%, and at *ρ* = 0.6 a single observation already gives 45%. Based on the simulations at matched false-positive rates, the power to detect a true +50% change rises from 0.13 for the population rule to 0.28–0.39 for the individual rule at *ρ* = 0, and to 0.97 at *ρ* = 0.9. These results are consistent with those of Drescher et al. (2013).[8]

**Table 4:** Operating characteristics of the two rules. 40,000 individuals per row.

| **rho** | **n** | **FPR ind** | **FPR pop** | **Power ind** | **Power pop** | **MDC ind (emp)** | **MDC ind (theory)** | **MDC pop (emp)** |
|---|---|---|---|---|---|---|---|---|
| 0.0 | 1 | 0.0250 | 0.0250 | 0.2823 | 0.1336 | 76.9910 | 74.9302 | 157.2329 |
| 0.0 | 3 | 0.0250 | 0.0250 | 0.3488 | 0.1388 | 65.3967 | 64.8888 | 153.7379 |
| 0.0 | 5 | 0.0250 | 0.0250 | 0.3756 | 0.1336 | 63.1512 | 64.6376 | 155.9026 |
| 0.0 | 10 | 0.0250 | 0.0250 | 0.3878 | 0.1348 | 61.2710 | 61.8011 | 157.2400 |
| 0.3 | 1 | 0.0250 | 0.0250 | 0.3871 | 0.1348 | 61.9493 | 61.2774 | 157.4541 |
| 0.3 | 3 | 0.0250 | 0.0250 | 0.4177 | 0.1321 | 57.6978 | 58.1089 | 156.9009 |
| 0.3 | 5 | 0.0250 | 0.0250 | 0.4103 | 0.1192 | 58.3549 | 57.9867 | 161.2194 |
| 0.3 | 10 | 0.0250 | 0.0250 | 0.4174 | 0.1316 | 57.2662 | 56.5925 | 158.5047 |
| 0.6 | 1 | 0.0250 | 0.0250 | 0.5661 | 0.1253 | 45.4877 | 45.0722 | 157.8749 |
| 0.6 | 3 | 0.0250 | 0.0250 | 0.5784 | 0.1296 | 44.9951 | 44.8112 | 157.9618 |
| 0.6 | 5 | 0.0250 | 0.0250 | 0.5645 | 0.1246 | 45.5235 | 44.7910 | 160.3472 |
| 0.6 | 10 | 0.0250 | 0.0250 | 0.5859 | 0.1315 | 44.4208 | 44.1119 | 156.7705 |
| 0.9 | 1 | 0.0250 | 0.0250 | 0.9701 | 0.1398 | 22.9305 | 22.9505 | 150.9361 |
| 0.9 | 3 | 0.0250 | 0.0250 | 0.9758 | 0.1279 | 22.5899 | 22.1631 | 159.0124 |
| 0.9 | 5 | 0.0250 | 0.0250 | 0.9819 | 0.1246 | 21.2307 | 21.7115 | 160.5225 |
| 0.9 | 10 | 0.0250 | 0.0250 | 0.9862 | 0.1336 | 20.9896 | 21.1223 | 154.4291 |

**Key**: rho = serial correlation ρ; n = number of the individual’s own legacy observations available to the individual-referenced rule; FPR ind = realized false-positive rate of the individual-referenced rule calibrated to α = 0.025 by construction; FPR pop = realized false-positive rate of the population-referenced rule, likewise calibrated to 0.025 so the power comparison is comparable; Power ind= proportion of true +50% changes flagged by the individual-referenced rule; theoretical counterpart is Eq. 12 with PEV from Eq. 9; Power pop = proportion of true +50% changes flagged by the population-referenced rule with theoretical counterpart is Eq. 12 with PEV replaced by PEV\_pop of Eq. 9b; MDC ind (emp) = smallest percent change the individual-referenced rule detects, read off the simulated null distribution; MDC ind (theory) = the same quantity from Eq. 11; MDC pop (emp); Smallest percent change the population-referenced rule detects. Near 157% because its null variance is the full V of Eq. 1b.

## DISCUSSION

Our studies shed light on the use of, and reliance on, a target individual’s own longitudinal data relative to population data in three scenarios of relevance to precision medicine research and practice. Three important insights arise from these studies. First, the three scenarios have different implications for the amount of longitudinal data necessary for achieving accuracy in claims about the health status of the target individual: information about an individual’s baseline level (or y-intercept for a trajectory analysis) grows with *n* and begins at B₁ = 0.81 and rises quickly, but information about a slope grows as ∼n³/12 from a starting value of exactly 0.0. Second, serial correlation is not uniformly detrimental across the 3 scenarios: it negatively impacts the estimation of an individual’s baseline level (or y-intercept) but positively affects both slope estimation and short-time horizon or forecast (e.g., gap=1) predictions – at ρ = 0.9 slope reliance is more pronounced than the mean of the baseline values’ reliance on a target individual’s data by *n* = 16. Third, inter-individual variation has an obvious impact on the need for establishing a target individual’s health status and trajectory using data on them: the more individuals differ, the fewer of their own data points are needed before their own data dominate population data for relevant estimations.

For Scenario 1, the need for relying on a target individual’s data is obvious: as noted, a single prior observation already carries 81% of the weight, three carry 90% and ten carry 96% at ρ = 0.3. Serial correlation negatively affects this but does not reverse this trend. For Scenario 2, the intercept behaves exactly as the baseline mean does, but the slope does not. W_slope_ is exactly 0.0 at *n* = 1 and reaches one half only near *n* = 7 for τ_b_ = 0.05, and for ρ = 0.3 it is 0.11 at n = 3, and for 0.33 at n = 5. The prediction scenario is different: *PEV_ind_* falls monotonically with *n*, but rises with the forecast horizon, as expected. As noted previously, the role of τ_b_ in the context of estimating trajectories deserves emphasis here, as Equation 10 for W_slope_ places weight on the individual’s own slope in proportion to M₂₂τ_b²/σ², so the same *n* yields very different reliance weights depending on how much individuals actually differ (i.e., how big τ_b_ is). This has a practical consequence for study design suggesting that τ_b_ could be estimated from pilot data before committing to the use and perhaps costly investment in individual data for estimating rates of change, because a marker with a small τ_b_ does not support large data collections on each individual at any feasible history length, while a marker with a large τ_b_ supports them, in some instances, even with a small *n*.

For Scenario 3, the gain from using a target individual’s data is large. A population-referenced rule at a 2.5% false-positive rate cannot detect an increase below 157%, because its null distribution must absorb between-individual variation. One prior observation brings this to 75% at ρ = 0, five to 65%, and at ρ = 0.6 a single observation already gives 45%. In simulation at matched false-positive rate, power to detect a true +50% change rose from 0.13 for the population rule to 0.28–0.39 for the individual rule at ρ = 0, and to 0.97 at ρ = 0.9. This phenomenon is consistent with the guidance of Drescher et al. (2013) suggesting that a strategy leveraging individual longitudinal data detects ovarian cancer earlier than a single fixed population-based threshold.

The importance of these findings for practical settings is obvious: characterizing a level, for example a baseline reference value, or a personalized screening threshold of the kind described in McIntosh et al. (2002), argues for widely temporally spaced observations, since correlated observations create redundancies in information.

Estimating a rate of change or detecting a future value’s deviation from an individual’s historical data suggests the opposite: correlation raises both reliance on a target individual’s data for slope estimation and short-horizon predictability: at *ρ* = 0.9 the slope is more reliably estimated than the baseline/y-intercept. However, the period of time over which a trajectory or prediction is needed may suggest frequent measurement is impractical (e.g., collecting data every day to capture serial correlation between the observations is not relevant for establishing a trajectory over a year). Across all three scenarios, inter-individual variation is what justifies the use of a target individual’s longitudinal data. A marker for which individuals do not differ very much (small D relative to *σ*^2^) will never justify a reliance on any one individual’s history, however long that history becomes.

The studies and results described come with some important caveats. We assumed that the trajectory of interest is linear in time, so a health metric that is curvilinear and changes sharply at disease onset — a case of practical interest in cancer screening — would need to be assessed with different models (note: the results here describe the healthy-state trajectory for which, e.g., a deviation is measured against, and not the post-onset course). The AR(1) structure assumes equally spaced observations, and irregular spacing calls for a continuous-time analogue such as an Ornstein-Uhlenbeck kernel or other constructs.[10, 12] Mixed models of the type we have adopted and outlined in equations 1-4 can be extended to accommodate non-uniform longitudinal data points within and among individuals (which is a much more realistic situation), but how different any one individual’s time intervals may be from others’ will likely impact reliance weights significantly. For example, if the time horizon or forecast length for making predictions is long, based on the last observed time point on a target individual, but not for individuals in the population given times when data were collected on them, then reliance on population data could be larger than in other contexts. The percent-change results are derived on the log scale, where a fractional change is an additive shift and a metric without a usable log-normal representation would need similar analyses redone on the appropriate transform. Also, our analyses have focused on statistical detection properties and not on clinical interpretation or use.

Possible extensions of our methods and analyses include exploring covariate effects, multivariate phenomena, and settings where there is a factor that mediates the relationship between, e.g., time and a health metric of interest. In addition, in addressing the issue of the level of heterogeneity in the population, e.g., τ_b_, one could embark on pilot studies to determine the resolution necessary for making recommendations for an individual (e.g., by pursuing cluster analyses or analyses designed to validate the identification of appropriate digital twins or synthetic controls for a target individual).

Finally, studies exploring the broad interaction effects of combinations of parameter values (e.g., τ_b_ and ρ) on the use of data on a target individual vs. population data are needed to contextualize our studies and cover a broader variety of settings than those similar to the studies by McIntosh, Drescher and colleagues.[7, 8] Despite these caveats, our analyses and results suggest that a relatively small number of data points collected on a target individual can help solidify inferences about their health status and trajectory. This should motivate not only further investigation into the use of individual-level vs. population-level data in making health claims about a target individual, but also actual clinical and research practices that focus on individual patients.

## ACKNOWLEDGEMENTS

NJS is supported in part by NIH grants: U19AG023122-16; UH3 AG064706; and U19 AG065169 and UH3 AG064706-05S1; and U19 AG065169. The content is solely the responsibility of the authors and does not necessarily represent the official views of the National Institutes of Health. The authors would like to thank the nonprofit 501c(3) XPRIZE Foundation for support of the clinical trials and competition; XPRIZE Healthspan receives support from Co-Title Sponsors Hevolution Foundation and Chip Wilson / SOLVE FSHD, in addition to contributions from benefactors including Christian Angermayer, Carl B. Barney, the Blundy Family, Kas Bordier, Peter H. Diamandis, Charlie and Lorie Epstein, the Eleanor and Howard Morgan Family Foundation, Dana and Rob Hamwee, Daniel Krizek, Nancy and Howard Marks, Chris Ouwinga, Christian Peneff, SeneGence, Mark S. Siegel, Todd and Karen Wanek, Sergey Young, and an anonymous donor.

---

**Supplementary Figure 1.**
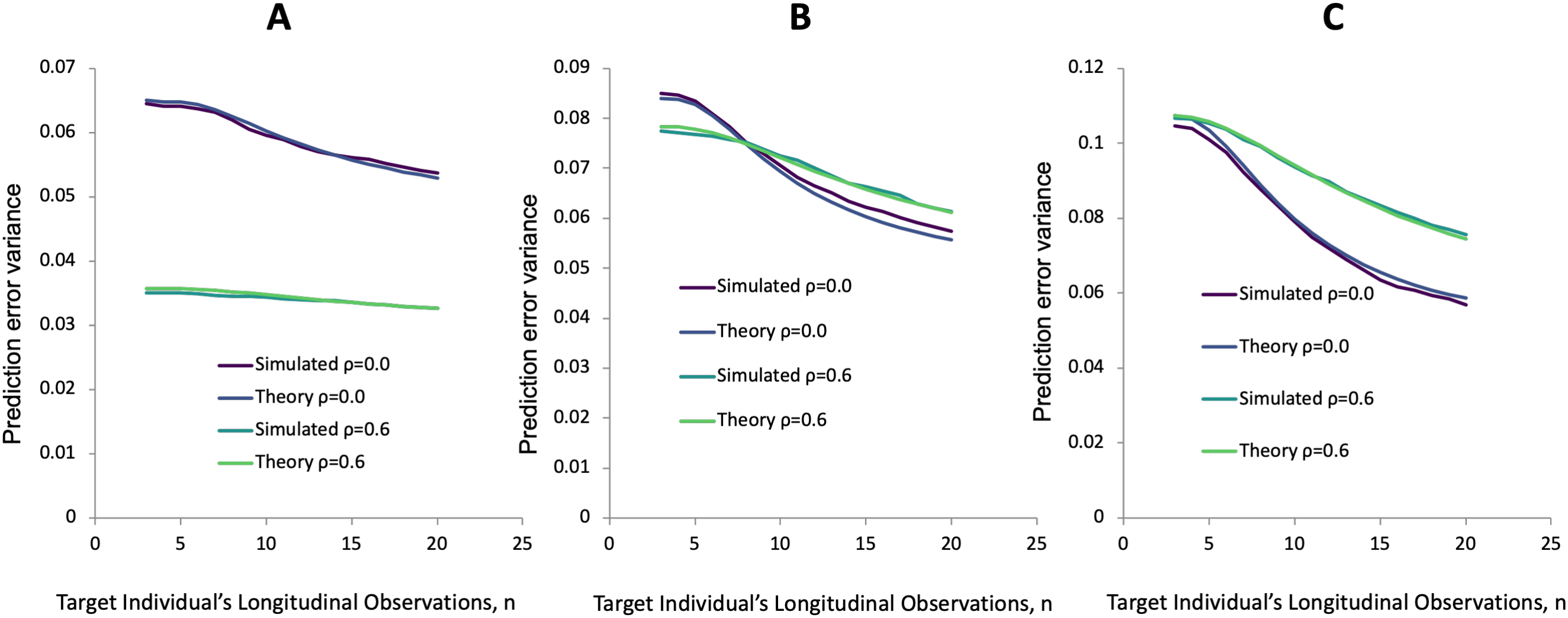
Prediction error, *PEV_ind_*, estimated from 4000 simulation studies (‘simulated’) and its closed form solution (‘theory’) from equation 12 (y-axis) plotted against the number of equally spaced longitudinal observations, *n*, on the target individual for three forecast horizons for serial correlations of 0.0 and 0.6 with all other parameters fixed. (A) Forecast horizon = 1 gap unit. (B) Forecast horizon = 3 gap units. (C) Forecast horizon = 5 gap units.

**Supplementary Figure 2.**
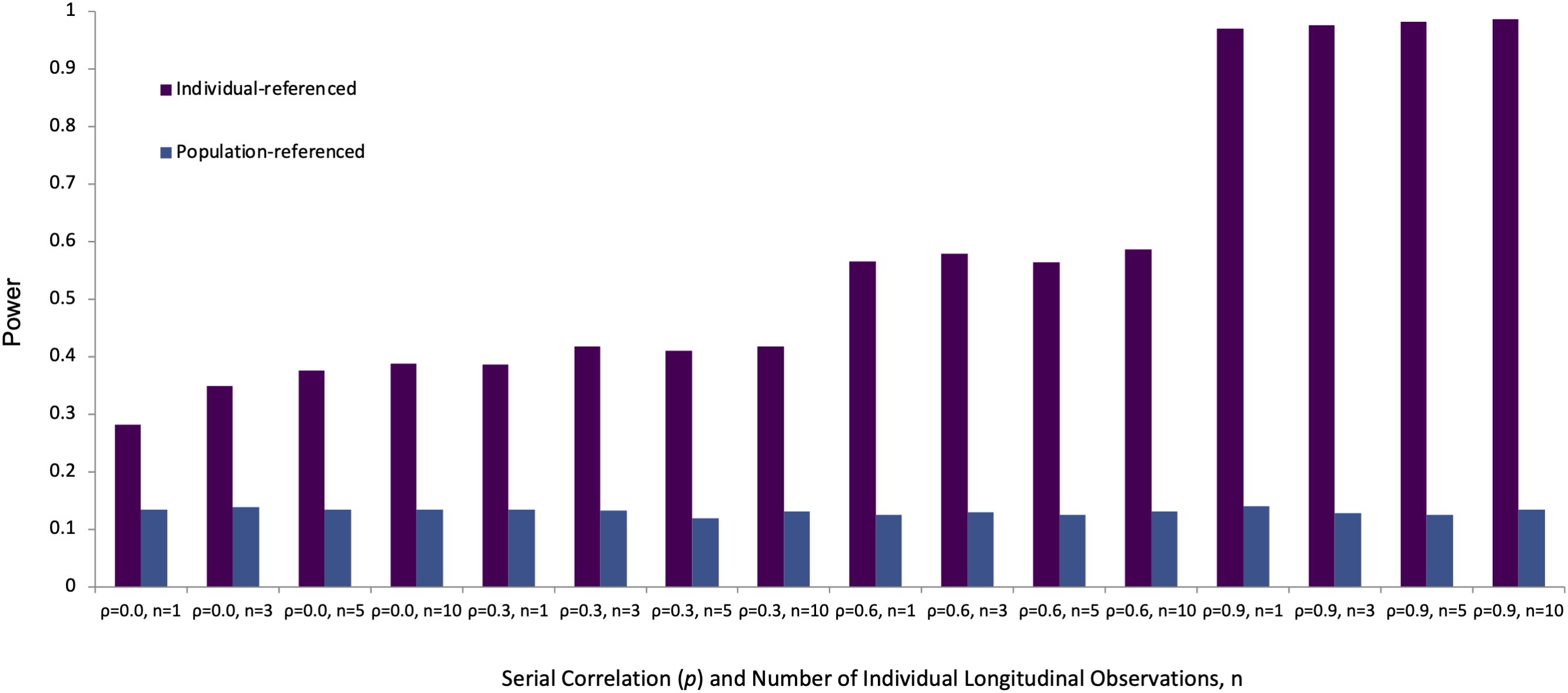
Power (y-axis) of a study to flag a true +50% change at 1 gap unit in the future for a target individual-based prediction rule (equation 12) vs. population-based prediction rule (equation 13) as a function of the number of equally spaced longitudinal observations, *n=1, 3 or 5*, on the target individual (x-axis) for serial correlations of 0.0, 0.3, 0.6, and 0.6 with all other parameters fixed. The individual-referenced rule dominates at every n and ρ, and its advantage widens sharply with serial correlation

**Supplementary Table 1:**
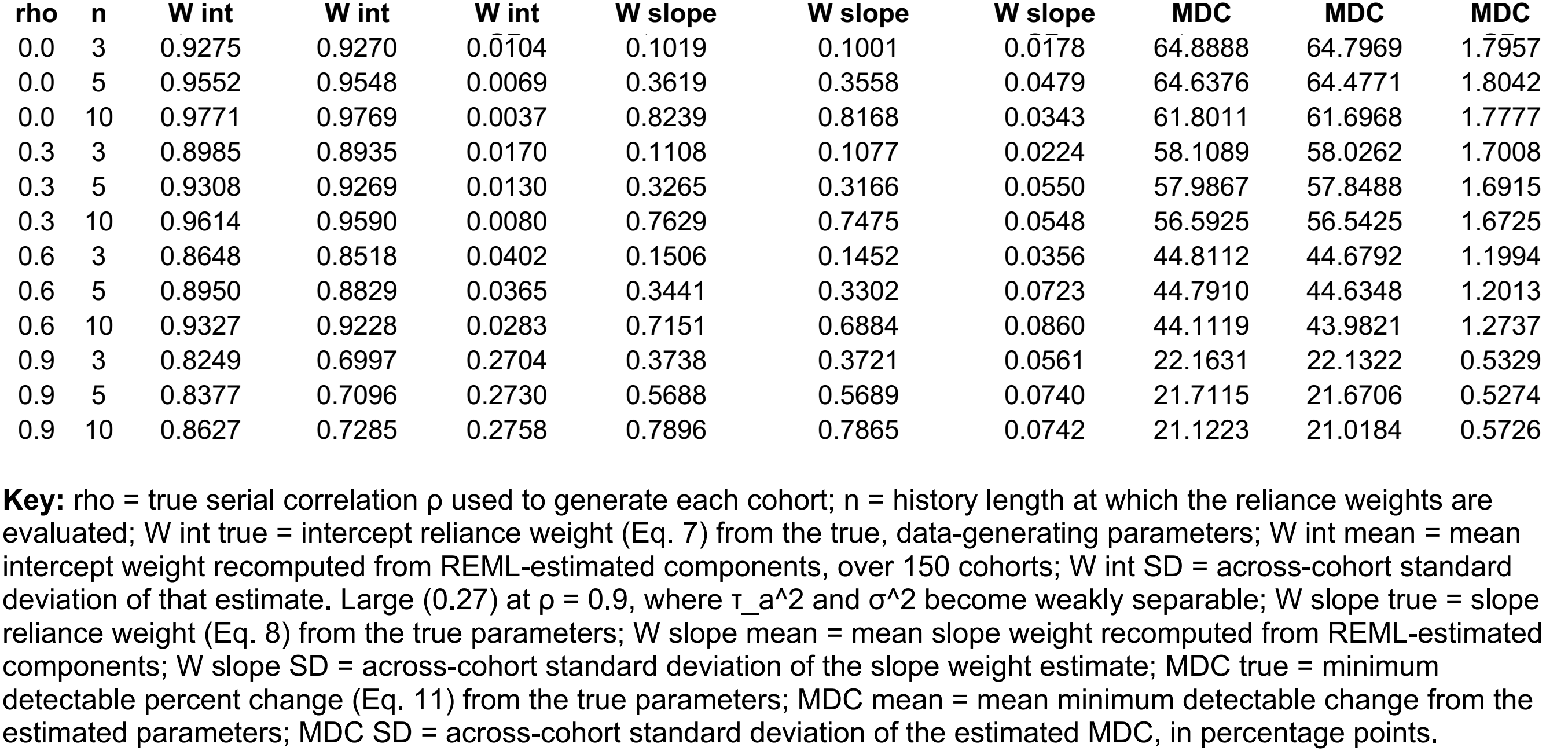
recovery of the reliance weights and detectable change from REML-estimated variance components. 150 cohorts per row.

